# As tight as necessary and as wide as possible: Optimizing the bar spacing of seal-exclusion gates to prevent seal by-catch with minimal effect on fish catch in commercial fyke net fishery

**DOI:** 10.64898/2026.12.09.771714

**Authors:** Juha Taskinen, Jouni Taskinen, Jukka Jokela

## Abstract

Seal proof fyke nets are essential for sustainable fishery and protection of the endangered Lake Saimaa ringed seals (*Pusa saimensis*). In Lake Saimaa fyke nets are required to have a seal exclusion gate at the net entrance. The bar spacing of the gate is not allowed to be wider than 15 cm. However, in the past 4 years 3 seals have drowned in the legal fyke nets. We tested how fish catch is affected by narrower bar spacing. We installed three commercial design fyke nets in Haukivesi (Lake Saimaa) with removable seal-exclusion gates. We rotated gates with three vertical bar dimensions (7 x 40, 10 x 40, and 12.5 x 26 cm) weekly among the three fyke nets for 14 weeks in the summer 2026. We collected the catch weekly and sorted it by species for commercial (N = 415) and release catch (N = 802). Our results show no effect of the vertical bar spacing on the number or size of the fish. The commercial catch of pikeperch, pike, bream or perch was not affected by the gate bar spacing, suggesting that reducing the allowed bar spacing to 7 cm would not affect the fishery.

## Introduction

Landlocked Saimaa ringed seal (*Pusa saimensis,* Nordquist 1899) is one of the most endangered mammals of the world (Kunnasranta et al., 2021). Due to intensive conservation efforts the seal population has increased from <200 individuals in 1960s to the estimated present population size between 500-600 individuals (Kunnasranta et al., 2021). By-catch mortality in fishing gear presents one of the key challenges for the conservation of seals (Jounela et al., 2024). In 2026 alone 13 seals died as a by-catch, both in legal and illegal fishing gear (Metsähallitus, 2026a). Between 2005-2024, 112 seals (21% of all recorded deaths) have died as by-catch (Metsähallitus, 2026b). Consequently, gill-net fishing is strictly regulated in seal populated areas (Jounela et al., 2024). Fishing regulations are debated and revised frequently in a dialog among the interest groups (Jounela et al., 2024). Matching the interests of commercial and recreational fishing and seal conservation is challenging but achieving both sustainable fisheries and seal conservation is important for the local communities (Tienhaara et al., 2024).

A great promise for the future of commercial fishing is the ongoing transition to seal-proof fyke nets in seal populated areas where gillnetting is prohibited. Seal-proof fyke nets provide sustainable catch which can support professional fishers. Fyke nets reduce fish by-catch and fish suffering as they keep the catch alive and allow releasing the by-catch mostly unharmed. In 2026, 36 fishers are permitted to use fyke nets at Lake Saimaa with nets totalling over 50 000 catch days annually (Keskinen et al., 2026). The commercial catch of pikeperch with fyke-nets in the Lake Saimaa area was ∼52 tonnes (t), which corresponds to 30 % of the total pikeperch catch (Keskinen et al., 2026). Fyke nets are required to have a seal-exclusion gate installed at the entrance, with a maximum clear bar spacing of 15 cm at its narrowest dimension (Hentinen et al., 2025). The shape of the bar space, nor the vertical/horizontal dimensions of the space are not regulated, for example, 15 x 30 cm horizontal x vertical spacing is allowed.

Unfortunately, between 2023-2026 five seals have drowned in legal fyke nets (Auttila, 2026). For example, in summer 2026 a 14 kg female seal drowned in a legal fyke net with a seal-exclusion gate designed according to regulation. In 2023 a 19 kg young seal was found in a fyke net with 12.5 cm clear bar spacing in the gate. Similarly, in year 2024 a 16 kg seal drowned in a fyke net with 12.5 cm spacing in the gate. It appears that the 15 cm clear bar spacing is too wide to prevent young-of-the-year from entering the fyke nets (Auttila, 2026). For young seals the head dimensions define the smallest clear bar spacing the seal can squeeze through. In tests with deceased young seals a 7 cm spacing is found to be small enough to exclude all young seals (Auttila, 2026). The approved clear bar spacing of 15 cm is more than twice the safe distance. The policy was set to 15 cm as a compromise because it was assumed that 15 cm would prevent most seals from entering, and that a smaller bar spacing would significantly reduce the fish catch (Hopkins & Keskinen, 2025). Unfortunately, the 15 cm clear bar spacing seems too large to protect young seals. Therefore, it is important to know how a narrower bar spacing would affect the fish catch. The goal needs to be a fyke net design that excludes the seals but does not exclude the fish. Now we do not know if this is possible and how.

To address this knowledge gap, we conducted a field experiment to find out how narrower gate bar spacing affects the fish catch. Our hypothesis was that if gates with narrow bar spacing prevent fish from entering the fyke nets, we would observe less commercial catch and generally smaller fish in the fyke nets equipped with narrow bar spacing. To test this hypothesis, we used three different gate designs and rotated the gates in fixed commercial fyke nets for the summer season 2026. Our results strongly suggest that even the 100% seal safe 7 cm bar spacing does not affect fish catch.

## Material and methods

### Study sites

We installed three commercial fyke nets in Haukivesi (Lake Saimaa) in spring 2026 (Viivyttäjä: 62.0183° N, 28.6035° E; Vehkasalo: 62.0054° N, 28.6685° E; Haisi; 61.9989° N, 28.6289° E; WGS84). Haukivesi is one of the large basins of Lake Saimaa and one of the core areas for the Saimaa ringed seal population. Commercial fishing permits for the fyke nets were granted by Metsähallitus Parks and Wildlife that governs fishing on state owned waters. Same locations have also been used earlier for commercial fishing by Juha Taskinen. Accordingly, commercial catch in these three nets was processed for the market.

### Fyke nets

Fyke nets were constructed by Juha Taskinen. Fyke nets were installed so that the fish base (9 x 21 m) was placed in 6-7m depth with 76 m guide nets leading the fish to the mouth of the fish base. Fyke nets were anchored permanently in place and only removed for the winter. Each net was equipped with a removable seal-exclusion gate welded from 6 mm stainless steel bars (80 x 80 cm). These seal-exclusion gates are compulsory in Lake Saimaa to reduce the by-catch mortality of Saimaa ringed seals. Gate was attached to the lead funnel of the net so that it was easy and quick to change when the catch was collected. The gate dimensions used here always refer to clear bar space of the gate. All gates had vertical bars defining the narrowest dimension of the bar space. Horizontal bars were used to reinforce the structure.

The three entry-prevention gates used in the experiment had a grid with 7 x 40, 10 x 40 and 12.5 x 26 cm horizontal x vertical space (Figure 1). Gates were always installed so that the bars of the grid were vertical. How seal-entry prevention devices used in fishing gear affect the fish catch is surprisingly little studied (Ljungberg et al., 2022; van der Reijden et al., 2027), but solutions allowing or preventing fish passage are a central research topic in hydropower engineering (David et al., 2022; de Bie et al., 2018; Ebel, 2016). Design of fish prevention screens used in hydropower installations relies on a 1/10 rule for deciding the bar space determining which size fish can pass the screens (David et al., 2022). The rule states that fish can pass through screens if the bar width is more than 1/10 of their length. For example, if we apply the rule here, we predict that 7 cm horizontal space would prevent all fish larger than 70 cm from entering the net.

**Figure 1.**
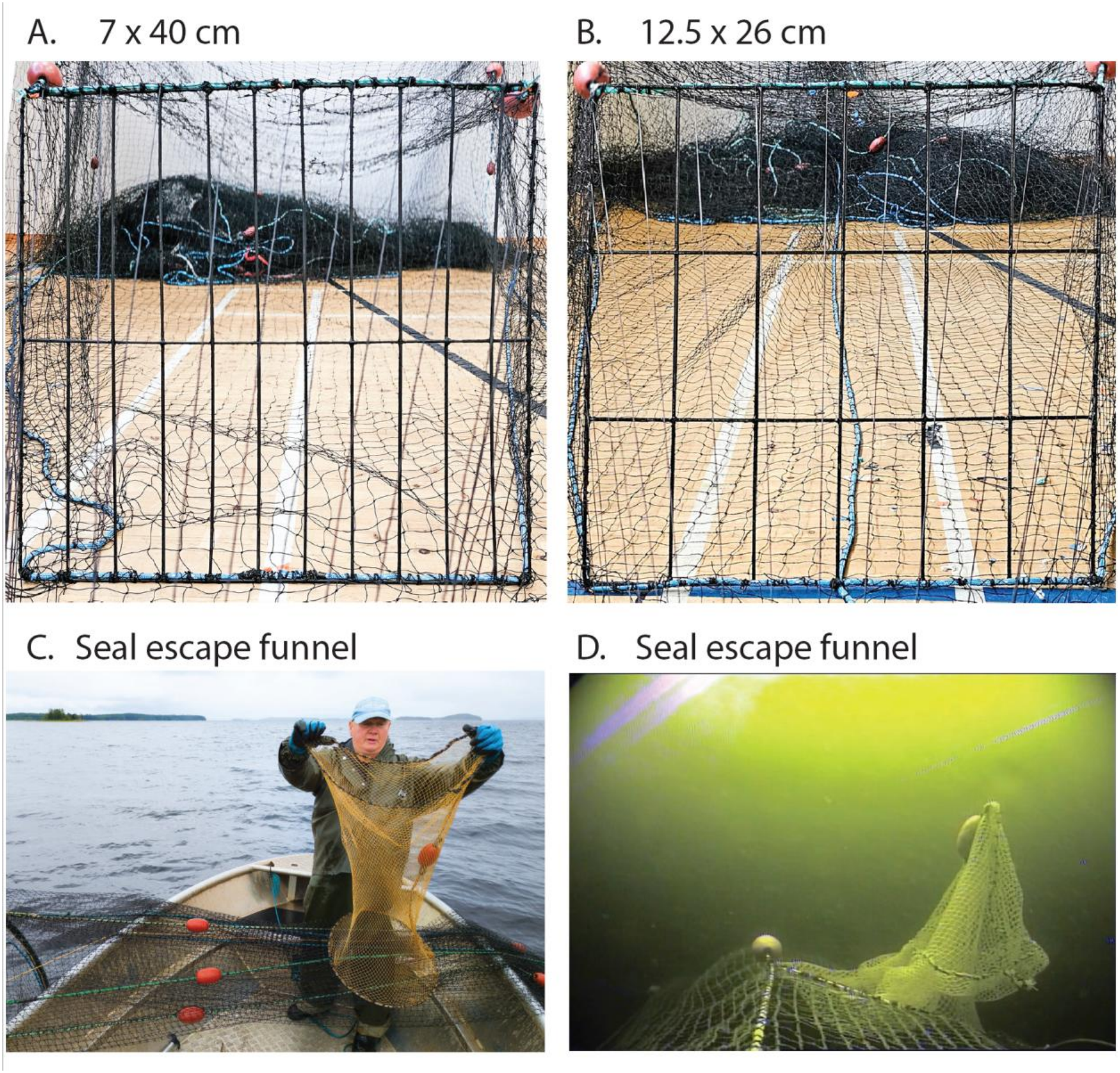
(A, B). Fyke nets were equipped with exchangeable seal-exclusion gates (80 x 80 cm). Three different bar spacings were tested: 7 x 40 cm (A), 10 x 40 cm (not shown) and 12.5 x 26 (B). Note that each of these gates had a narrower than the allowed 15 cm maximum clear bar spacing at its narrowest dimension. This was because we knew that 15 cm bar spacing is not safe for the seals. As the widest bar spacing we used, 12.5 cm, was also considered unsafe, we equipped the fish base of the net with a seal escape funnel (C, D; presented by Juha Taskinen in C) that would open when a trapped seal would try to escape the net. This was a safety measure providing an escape route for the seals. No seal entered the nets and the seal escape funnels remained closed throughout the season and had no effect on the fish catch. (D) An escape funnel in an active net.

### Experimental design

Nets were checked every week on Wednesdays for 14 weeks (Figure 2), starting 4^th^ June, which ended the first 7-day catch period. Three gates with different bar spacing were rotated in a sequence for the whole season. In other words, each gate was used at each site for a total of 4-5 different weeks. Rotation schedule is presented in Figure 2. The purpose of the rotation-design was to allow analysis of the effect of bar spacing independent of the fixed location effects and balancing the design over the study season.

**Figure 2.**
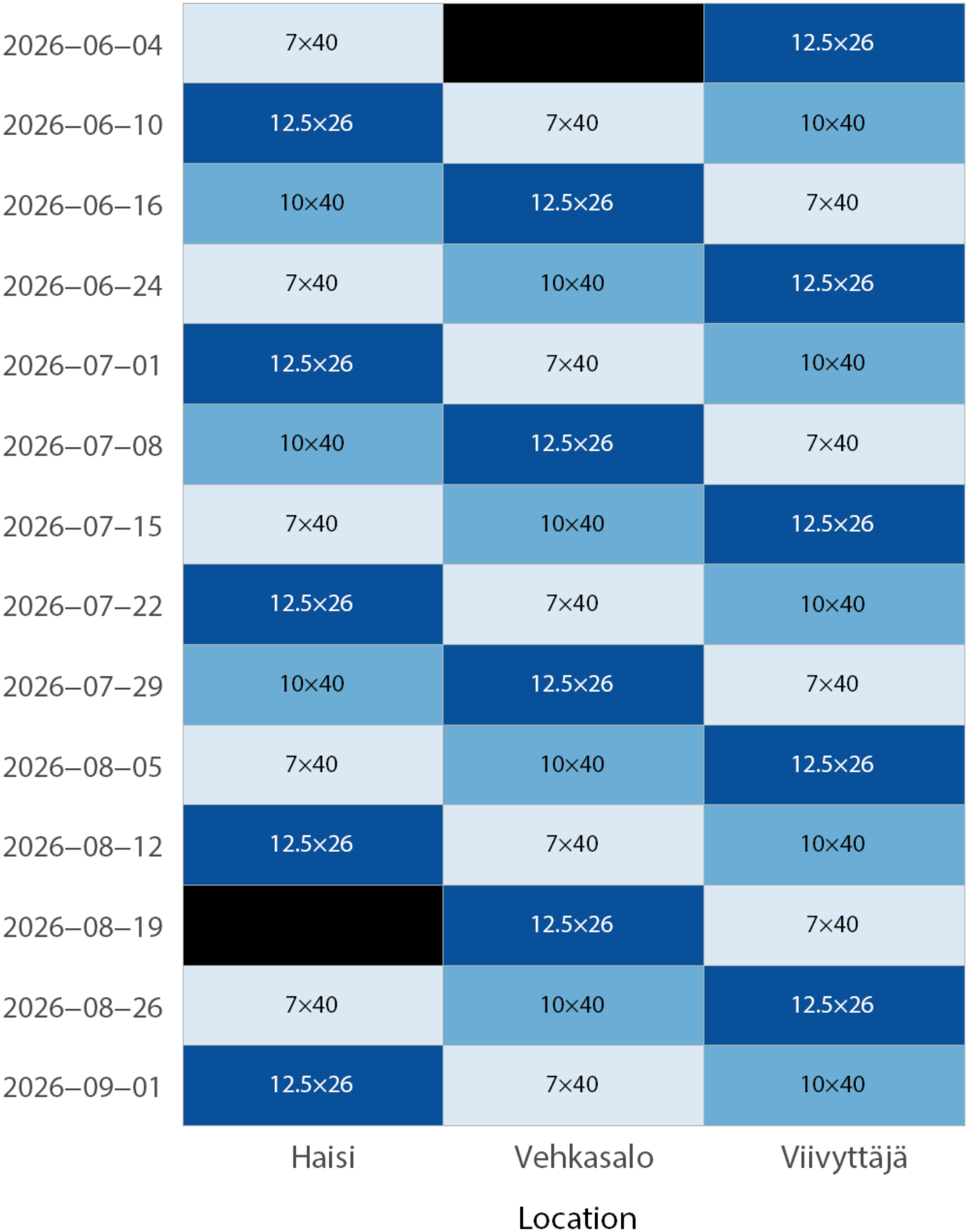
Fyke nets were installed in three locations 4^th^ June 2026 for 14 weeks. Removable seal-exclusion gates (80 x 80 cm) had three different bar spacing and were rotated weekly when the catch was collected. Diagram shows the bar spacing (cm) that was applied for each catch week. Black weeks indicate net failure due to loose anchoring.

Two nets failed and produced no catch for the week of failure (Figure 2). Failure was due to failing anchoring in heavy weather.

### Data analysis

Catch was measured and noted by the boat crew. Length measurement was always taken by the same person (1^st^ author). Each fish was measured to 0.5 cm and sorted by species and size. By-catch was separated from the commercial catch and released after measuring. Data on roach (*Rutilus rutilus*, N = 16) and signal crayfish (*Pacifastacus leniusculus*, N = 3) were not included in the analysis.

Statistical analyses were conducted using R version 4.5.3. In the used linear and generalized linear mixed models “random effects” always refer to random intercepts unless otherwise mentioned. We used two response variables in separate analyses; the number of fish caught per week and the length of fish. Fixed factors in all models were the bar spacing of the seal-exclusion gate (Figure 1), fish species (perch *Perca fluviatilis*), pike *Esox lucius*, pikeperch *Sander lucioperca*), bream *Abramis brama*), and their interaction. Fixed factors were evaluated with a type III analysis of variance (length) and type III analysis of deviance (catch). To infer the effect of bar spacing on the commercial catch, we included separate analyses of the commercial catch for the same response variables.

Effect of bar spacing on number of fish (catch) was analyzed with a generalized linear mixed model using a negative binomial error distribution (nbinom2, quadratic relation of variance to the mean) and log link function (glmmTMB-package). Catch data (number of fish per week) was overdispersed, therefore negative binomial errors were used. Fixed effects included gate type, fish species and their interaction. Models with different random effects, including location, date and catch event, were compared using AIC inference and the model with lowest AIC value was chosen.

We chose to use location and sampling date as additive random effects in the analyses of total catch (all fish caught, including both release and commercial catch). Unlike in analysis of fish length (see below), catch event (location x date) did not explain the largest proportion of variance. Models including both location and sampling date as random effects provided the best fit according to AIC (AIC = 816.2). Although support for the date effect was modest (likelihood-ratio test: χ² = 3.25, df = 1, p = 0.072), temporal variation accounted for a substantial proportion of the random effect variance and was therefore kept in the final model.

Similarly to total catch, for commercial catch only, the model containing random intercepts for location and date received the strongest support (AIC = 646.2). Models omitting either date or location were less well supported (ΔAIC ≈ 4), indicating that both sources of variation contributed meaningfully to explaining catch variation. Inclusion of catch event (date x location) as a random effect was not supported, as its estimated variance was effectively zero (SD < 0.001) and model fit deteriorated (AIC = 648.2). Consequently, a model including additive random effects for date and location was used.

Effect of gate bar spacing on size of fish was assessed using a general linear mixed model with catch event (date x location) as a random effect using lmer-package, with gaussian error and identity link function.

Catch event (location x date) was chosen as a random effect after comparing maximum likelihood fits of models with the alternative random effects (location, date, date x location). A random effect for catch event (date x location) substantially improved model fit, whereas an additional random effect of sampling date did not improve fit (ΔAIC = -1.0 after removing date; likelihood ratio test p = 0.305). Estimated marginal means and confidence intervals were calculated from the final model for each gate type and fish species.

Similar analysis of the effect of gate bar spacing on fish length was conducted for the dataset that only included the commercial catch. The model included the same fixed effects as above, but the random effect structure was different. Models including catch event or location as random effect resulted in singular fits with variance estimates of zero. The best-supported model therefore included date as the sole random effect (ΔAIC = 3.7 relative to the catch-event model; likelihood-ratio test for date: χ² = 5.79, p = 0.016).

In cases where the fixed effect interaction between fish species and gate bar spacing was statistically significant, we fitted species-specific models to examine if bar spacing selected species according to hypothesis (increase in numbers and length of the fish with increase in the bar spacing of the gate). In other words, we fitted a model for each species where the fixed effect was the gate bar spacing, and the random effects remained the same as in the model with all species included.

When satisfying models were achieved, we calculated estimated marginal means (emmeans) and 95% confidence intervals for size and number of fish caught. We report catch and size of the fish based on the emmeans and their 95% confidence intervals and statistical significance of the fixed effects.

## Results

We caught 1198 fish of the four commercial species during the study, 415 of which were of commercial size.

Bar spacing of the seal-exclusion gate did not affect the catch of any of the four target species (Table 1) and there was no statistically significant effect of bar spacing of the seal-exclusion gates on the number of commercial-size fish (Table 2).

**Table 1.** Total catch was not affected by the bar spacing of the seal-exclusion gates. Analysis of Deviance (Type III Wald Chi-Square tests) of fixed effects gate bar spacing, species and their interaction. The generalized linear mixed model (GLLM) N ∼ gate + sp + gate x sp + (1 | location + 1|date)) was fitted with package glmmTBM using nbinom2 error family and log link function.

| Effect | Chisq | Df | Pr(>Chisq) |
|---|---|---|---|
| Bar spacing | 3.61 | 2 | 0.1642 |
| Species | 75.63 | 3 | <0.0001 |
| Bar spacing x Species | 7.54 | 6 | 0.2736 |

**Table 2.** Commercial catch was not affected by bar spacing of seal-exclusion gates. Analysis of Deviance (Type III Wald Chi-Square tests) of fixed effects bar spacing, species and their interaction. The GLLM N ∼ gate * sp + (1 | location)) was fitted with package glmTBM using nbinom2 error family and log link function.

| Effect | Chisq | Df | Pr(>Chisq) |
|---|---|---|---|
| Bar spacing | 2.20 | 2 | 0.3330 |
| Species | 17.36 | 3 | 0.0006 |
| Bar spacing x Species | 5.03 | 6 | 0.5394 |

The results for the catch are summarized in Figure 3. Confidence intervals around the species-specific catch estimates were relatively wide, indicating that modest effects of bar spacing cannot be entirely excluded. However, number of fish caught did not exhibit the directional pattern predicted by the hypothesis that the narrower bar spacing prevents fish entry. None of the species studied showed a monotonic decrease in catch with narrower bar spacing, and for some species the narrowest bar spacing produced the highest catch (Figure 3: perch, bream). Together, these results suggest that within this range of bar spacing the effects on fish entry to fyke nets are minimal.

**Figure 3.**
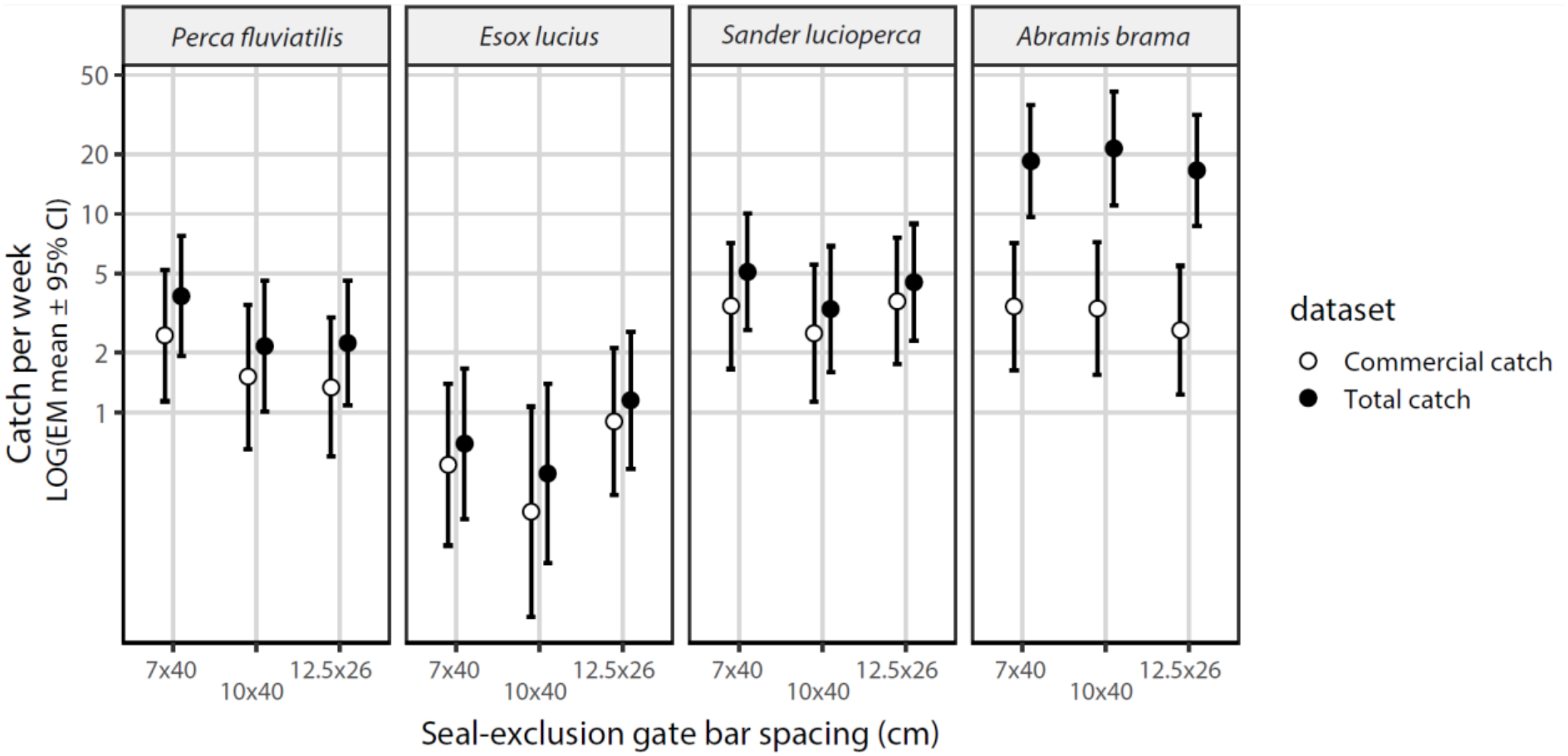
Catch (number of individuals ± 95% CI) by species and gate bar spacing. Commercial catch is shown with open symbols. Note that the y-axis is logarithmic.

As with the number of fish caught, the bar spacing of the three seal-exclusion gate types did not select fish by size (main effect of bar spacing on length of fish: *p* = 0.76403, Table 3; *p* = 0.7025, Table 4). Analysis revealed a statistically significant bar spacing × species interaction for total catch (Type III ANOVA, *F*_6,1176.5_ = 2.66, *p* = 0.014), indicating that length responses to bar spacing differed among the species. However, species-specific analyses of total catch found no significant effect of bar spacing on fish length for perch, pike, pikeperch or bream (all p > 0.24). Although mean lengths varied slightly among gate types, the patterns were weak and inconsistent among species (Figure 4, Figure 5). Importantly, no species exhibited the expected monotonic increase in length with increasing clear bar space. Consequently, the interaction appears to reflect minor species-specific differences in response patterns rather than strong size-selective effects of the gate designs.

**Figure 4.**
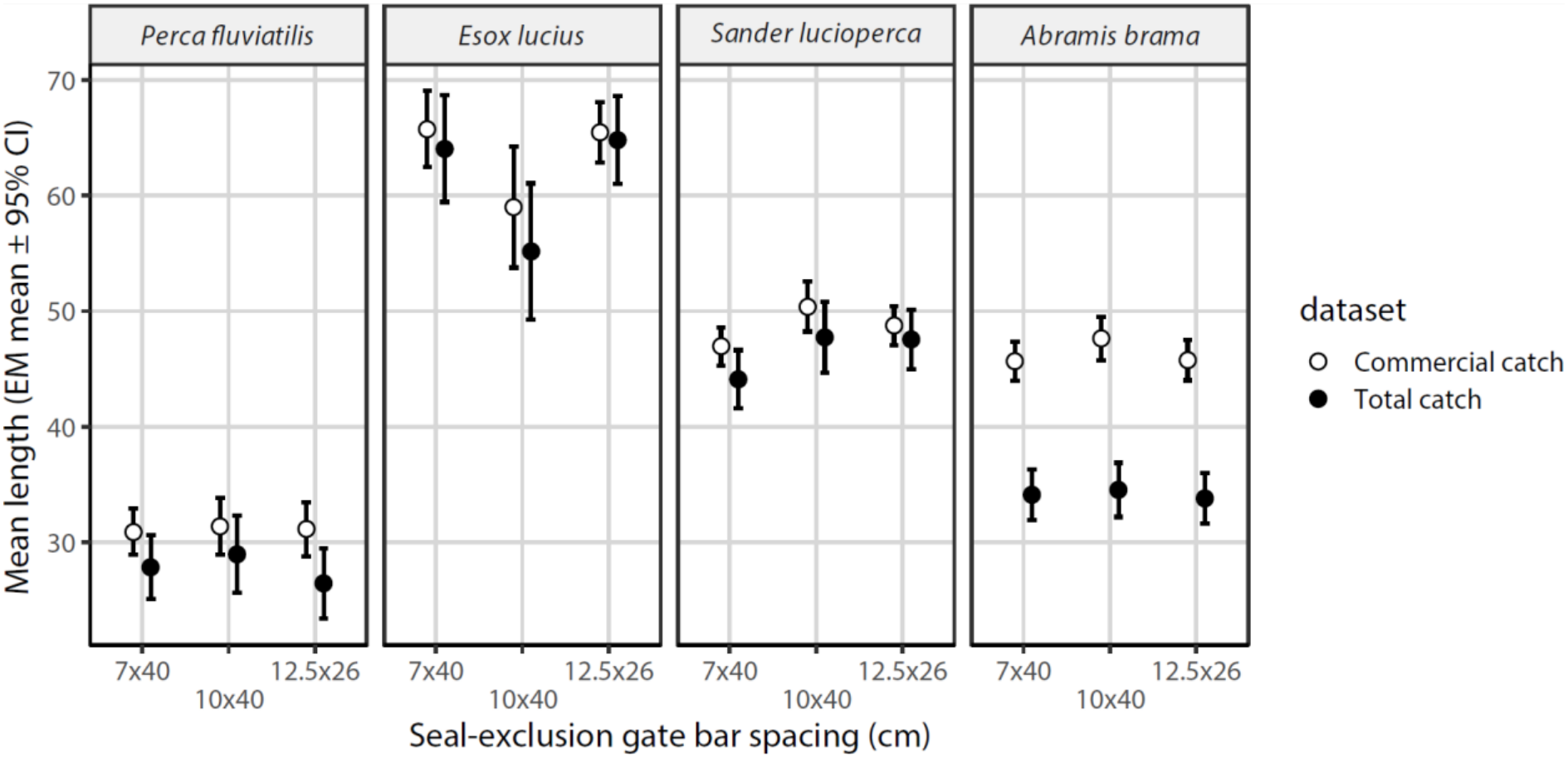
Mean length (cm ± 95% CI) of fish by species and gate bar spacing. Commercial catch is shown with open symbols.

**Figure 5.**
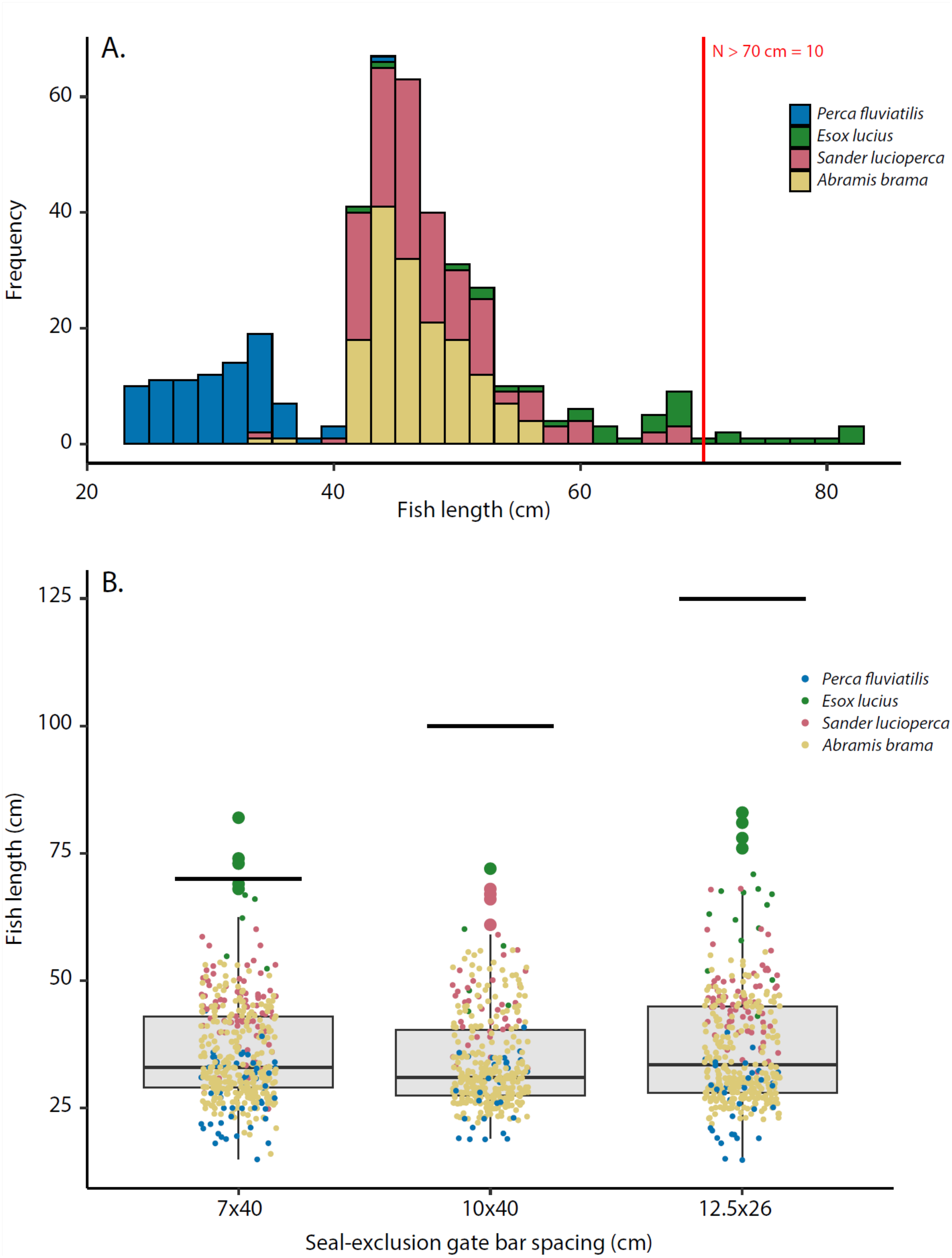
(A) Size distribution of commercial-catch fish by species and (B) box plot of the size distribution of the total catch by the gate bar spacing. Vertical red line in (A) delineates 70 cm size. Ten pikes were larger than 70 cm. In (B) large symbols show 5 largest fish in each gate bar spacing category. Colors indicate the species as shown in the legend. Each symbol in (B) represents an individual fish. Horizonal black bars indicate the expected exclusion size for compressiform fish (perch, pikeperch, bream) based on the assumption that fish cannot enter through a gap that is 1/10 of their length (David et al., 2022; de Bie et al., 2018; Knott et al., 2023). Pikes are expected pass through smaller gates as they are more elongate (Ebel, 2016).

**Table 3.** Size of individual fish in the total catch was not affected by the bar spacing of the seal-exclusion gates. Bar spacing x species interaction was significant in the linear mixed model (LMM), but species-specific analyses did not reveal any trends supporting the hypothesis that wider bar spacing would attract larger fish (see Results). The LLM model length ∼ bar spacing x species + (1|date x location) was fitted with package lmer using Gaussian error family and identity link function.

| Effect | Sum Sq | Mean Sq | NumDF | DenDF | F value | Pr(>F) |
|---|---|---|---|---|---|---|
| Bar spacing | 28 | 13.9 | 2 | 65.8 | 0.2702 | 0.7640 |
| Species | 40958 | 13652.6 | 3 | 1176.7 | 266.0475 | < 0.0001 |
| Bar spacing x Species | 818 | 136.4 | 6 | 1176.5 | 2.6583 | 0.0145 |

**Table 4.** Size of individual fish in the commercial catch was not affected by the bar spacing of the seal-exclusion cage. The LMM length ∼ bar spacing x species + (1|date) was fitted with package lmer using Gaussian error family and identity link function.

| Effect | Sum Sq | Mean Sq | NumDF | DenDF | F value | Pr(>F) |
|---|---|---|---|---|---|---|
| Bar spacing | 19.1 | 9.6 | 2 | 402.55 | 0.3534 | 0.7025 |
| Species | 22877 | 7625.7 | 3 | 395.64 | 282.1025 | < 0.0001 |
| Bar spacing x Species | 318.2 | 53 | 6 | 402.2 | 1.9618 | 0.0700 |

Very similar patterns, but even weaker differences among gate types, were observed for the commercial catch (Table 4, Figure 4). Hypothesis that gate bar spacing selects for specific size of fish was not supported by these results (Table 4, Figure 4).

## Discussion

By-catch mortality of Lake Saimaa ringed seals is one of the main concerns for protection of this iconic species (Jounela et al., 2024; Kunnasranta et al., 2021). Effective solutions to the problem require focused attention from all stakeholder groups. Consequently, the best policy to reduce by-catch mortality is continuously discussed among the stakeholder groups and the general public (Hentinen et al., 2025). Developing seal-safe fishing gear that also provides a sustainable catch and income for the professional fishers is one of the key goals for all parties. Fishers are more ready to switch to fyke-nets if they are known to provide a good catch and are allowed in areas and seasons when gillnets are prohibited to protect the seals from by-catch mortality (Hentinen et al., 2025; Hopkins & Keskinen, 2025; Tienhaara et al., 2024). Fyke nets already have great advantages for fishing as they keep the catch alive and especially during the warm water period do not require as frequent checking as gillnets where fish die soon after being caught. Fyke nets allow the small by-catch to be released with minimal damage and give an option to release very large reproductive individuals that are important for the fishery (Birkeland & Dayton, 2005).

Our study shows that it is possible to design fyke nets with an efficient seal-exclusion gate that has minimal effect on commercial catch (Figure 3, 4). Our results also show that all four commercial target species that provide the income for the fyke net fishery in Lake Saimaa are not avoiding fyke nets with narrower bar spacing at the gate (Figure 3, 4).

It is intuitive to assume that seal-exclusion gates that are designed to keep the seals out of the fyke nets would also deter fish and reduce catch. We did not compare fyke nets with and without the seal-exclusion gates because their use in mandatory in Lake Saimaa (“Fishing Act,” 2015; “Saimaa Ringed Seal Decree,” 2016). Instead, we examined how the clear bar space affects fish catches. The current legislation permits a maximum clear bar space of 15 cm (“Fishing Act,” 2015). Recent incidents demonstrate that this spacing is insufficient to prevent juvenile seals from entering the fyke nets (Auttila, 2026). We therefore asked whether gates with narrower clear bar spacing than the currently permitted 15 cm would still provide sustainable catches for the fishers.

We used commercial fyke nets, the lead author is a professional fisher, and the experimental setting was alike to commercial fishing. We used three different gate designs, all narrower than the regulated 15 cm clear bar space. We rotated the gates among fixed location fyke nets and repeated one-week catch units throughout the season to minimize both the location and temporal variation from interfering with the testing of the effect of the bar width on the fish catch. As we did not find a significant reduction in catch or size of the individual fish with respect to the clear bar space used in the gate, we conclude that using narrower bar spacing does not prevent fish from entering the fyke net. It would be possible to use a 7 cm rule, which prevents all seals from entering the net (Auttila, 2026), without affecting the fish catch.

Our results may appear counterintuitive as it is logical to expect that narrower bar space would deter fish. Interestingly, none of the four focal commercial species exhibited a monotonic increase in catch with gate size (Fig 3, 4, 5). This lack of directional response suggests that gate dimensions had little influence on the fish entry under the natural conditions of the study. The result might not be surprising when compared to standards developed in research on design of optimal hydropower fish prevention screens. Vertical-bar fish prevention screens are known to allow larger fish to pass through than horizontal bars. To exclude fish of certain sizes the bar space should not exceed 1/10th of the fish length (David et al., 2022; de Bie et al., 2018; Knott et al., 2023). In other words, 7 cm grid should allow all fish smaller than 70 cm pass. We illustrate this in Figure 5, which shows the size distribution of both commercial and total catch. In fact, fish larger than 70 cm were rare (Figure 5) and in our catch all the fish larger than 70 cm were pikes. Five largest pikeperch (>65 cm) were found in the 10 and 12.5 cm bar spacing fyke nets but also such large pikeperch were rare.

Our results differ from those reported by Hopkins and Keskinen (2025), who also used data from commercial fyke-net fisheries to evaluate the effects of seal-exclusion gate design. Hopkins and Keskinen (2025) concluded that reducing the dimensions of the gate openings substantially decreased fish catches, with reductions ranging from 20% to 70%. At first glance, these findings appear inconsistent with our results, which showed little effect of gate dimensions on catch.

However, an important difference between the studies lies in the shape of the openings that were tested. Hopkins and Keskinen (2025) evaluated gates with diamond-shaped openings of 14.1 × 14.1 cm and 12.2 × 12.2 cm. In contrast, their high-performing control gates consisted of vertically oriented bars spaced 13 cm apart and reinforced with horizontal bars every 26 cm. All gate designs tested in our study likewise consisted of tall, narrow openings formed by vertical bars, resembling the control design used by Hopkins and Keskinen (2025).

We therefore hypothesize that the shape and orientation of the opening may be more important than its minimum width alone. Evidence from fish-protection studies at hydropower facilities suggests that fish passage is influenced by opening geometry, with horizontal bars and square openings often producing stronger avoidance responses than vertically oriented openings (David et al., 2022; de Bie et al., 2018; Hillyard et al., 2010; Knott et al., 2023). Fish may be more willing to enter tall vertical openings than square or diamond-shaped openings of a similar minimum dimension.

Our results are consistent with this interpretation. Even the narrowest gate tested in our study (7 × 40 cm) produced catches comparable to those obtained with wider openings, including gate dimensions that were similar to the successful control design of (Hopkins & Keskinen, 2025) (Figures 3–5). These findings suggest that reducing the horizontal bar spacing alone has little effect on fish catches, provided that the vertical opening remains sufficiently large.

From a management perspective, tall, narrow gate openings may therefore represent an optimal compromise between seal exclusion and fish harvest. The narrowest gate design tested here (7 × 40 cm) prevented seal entry while maintaining fish catches comparable to those achieved with substantially wider openings.

Our results encourage follow-up studies testing the effect of the shape of the gate grid on fish catch. Existing studies, mainly in hydropower applications, show that fish respond differently to horizontally and vertically oriented exclusion structures, and that fish morphology is a primary determinant of passage through selective openings (de Bie et al., 2018, 2021; Jacques et al., 2025). However, direct tests of vertical versus horizontal gap orientation in passive traps or commercial fyke-nets appear to be lacking. This suggests a potentially important avenue for future development of seal-safe fyke-net designs.

Our results suggest that the present seal-exclusion gate policy for Lake Saimaa can be revised without significant effect on fish catch. Fishers should be informed of the optimal design of the seal-exclusion gates, especially that the critical factor for catch might be the narrow-tall design of the gate. Parallel to changing policy, it might be important to conduct further research that focuses on the fyke net design from the catch perspective. What are the optimal gap dimensions that do not deter fish, but are efficiently preventing seal entrance? Does the size of the gate frame or size matter? Should seal escape funnels be added as extra security? As there are different fyke net designs in the market, do they differ by their catch and suitability for seal-proof design? We believe that there is plenty opportunity to improve the fyke net fishery by designing better nets that still work to meet the expectations to protect Lake Saimaa ringed seals for death as a by-catch.

## Ethics statement

Permission to conduct research on fish was granted by the Animal Experiment Board of Finland (Regional Administration of Southern Finland), license number ESAVI/20086/2022. Fishing was part of a commercial fishing campaign.

## Artificial Intelligence (AI) Assistance Statement

Microsoft Copilot was used to assist with R code development, figure preparation, literature searches, and language editing. The authors reviewed and verified all outputs generated with AI assistance and are solely responsible for the analyses, interpretations, and conclusions presented in this manuscript.

## Data availability

All data and code are reposited to DOI 10.5281/zenodo.24894724.

## Author Contributions

Conceptualization: JuTa, JoTa

Formal Analysis: JJ

Funding Acquisition: JuTa

Investigation: JuTa, JJ

Methodology: JuTa, JoTa

Resources: JuTa

Validation: JuTa, JJ

Visualization: JJ

Writing – Original draft preparation: JJ

Writing – Review & Editing: JJ, Juta, JoTa

## Acknowledgements

We thank Emmi Kärkkäinen, Tommi Kröger and Eero Kröger for help in the field. We thank project funding from Itä-Suomen Kalaleader, Suomen Luonnonsuojeluliitto (Etelä Savo district), Lumimuutos Osuuskunta and Heidi Andersson Foundation.

